# AI agents can edit a simulated biological brain connectome

**DOI:** 10.64898/2026.12.08.772413

**Authors:** Siavash Shirzadeh Barough, Fatemeh Siavoshi

## Abstract

Complete wiring diagrams (connectomes) of biological brains are becoming available, and they can be turned into computer simulations. We built a method in which a general-purpose large language model edits such a wiring diagram directly. Without any training, and with only a few test simulations, it changes connections so that one function of the simulated brain changes while other functions are left unharmed. To test whether this works, we used a simulation of a complete nervous system, that of the adult male fruit fly, one of the largest complete connectomes available (164,506 neurons and 5.9 million connections in our simulation). AI agents received the connection strengths, the activity of the neurons, a goal written in plain language, and a small number of test simulations. Training and automatic search were not allowed, and every edit was scored on tests the agents never saw.

**Repair:** Simulations of this kind have a known fault in which every smell produces the same runaway activity; other groups have corrected it by hand. All five agents that were given neuron labels, and two of three that were given none, fixed it for eight smells they had never seen, by changing 0.14–0.38% of the connections after 5–9 test simulations. Responses to four stimuli of other kinds (touch, a visual threat and two movement commands) were unchanged wherever the unedited simulation behaved normally. The same number of random changes never fixed it (0 of 8). The agents agreed on the cause but repaired it in two different ways, and only one of these removed the fault itself.

**Rewrite:** Asked to make one attractive smell aversive, 11 of 13 agents succeeded on new trials by changing 0.11–0.67% of connections, and 7 of 13 did so without disturbing other smells. No agent succeeded without test simulations (0 of 3), and random changes never worked (0 of 16). A standard learning rule also solved this task, with about three times as many changes; a standard optimiser failed.

**Read:** Working out what the simulated brain was sensing from unlabelled activity worked only partly (38% correct; chance 12.5%). These results come from one species and one simplified model, not from a living animal. Within those limits, they are a proof of concept that AI agents can be told in words to repair or redirect a simulation built from a biological connectome, using small, targeted changes that hold up on unseen tests. Nothing in the method is specific to the fly.

## Introduction

The complete wiring diagram (connectome) of the adult fruit fly brain is now available [1, 2], and for the male fly it covers the brain and nerve cord together [3]. The chemical messenger used by each neuron can be predicted from the same images [4]. Together these allow a wiring diagram to be turned into a simulation. A simple spiking model built this way predicted which neurons respond to taste and touch [5]. Other groups fit the unknown parameters with machine learning [6] or estimate them from experiments [7]. In all of these, the model is changed either by a training method or by a scientist who already suspects which connections matter.

In late 2026 a different approach was described for artificial networks. A blog report showed that an LLM could read a network’s weights and write targeted changes to them from a plain-language goal [8]. Follow-up studies were more cautious: one found that reading weights gave only shallow information [9], one found that simpler methods could match the LLM once the right location was known [10], and one found that very few edits passed strict checks [11]. All of this work used artificial networks. In neuroscience, LLMs have been used to suggest settings for a coarse epilepsy model [12], and connectome models have been changed with a hand-written learning rule [13] or hand-made presets [14], and a fault in their smell centre has been corrected by hand [15, 16]. We did not find any study in which an LLM itself chooses which connections of a connectome-based simulation to change (search date 8 December 2026).

A connectome-based simulation of any brain is, in the end, a very large table of connections. We built a method that lets a general-purpose LLM edit such a table directly. With no training and only a few test simulations, the LLM chooses a small set of connections to change, so that one function of the simulated brain changes and other functions are left intact. Our hypothesis was that this is possible for a biological wiring diagram. If it is, an LLM could serve as an editor for brain models of any species: finding faults, testing ideas about what a circuit does, and designing changes to behaviour.

We tested this hypothesis in a simulation of a complete nervous system, that of the male fruit fly, with three tasks (Fig. 1). In the repair task, agents had to find and fix a known fault of such simulations [15,16]. In the rewrite task, they had to change how the simulation responds to one smell. In the reading task, they had to work out what the simulation was sensing. The agents were given nothing that is specific to flies beyond the data itself: a table of connections, the activity of the neurons, and a goal in plain language. Because claims in this area have not always held up [11], we scored every result on tests the agents never saw, compared every edit with random changes of the same size, and report every agent we ran, including the failures.

**Figure 1.**
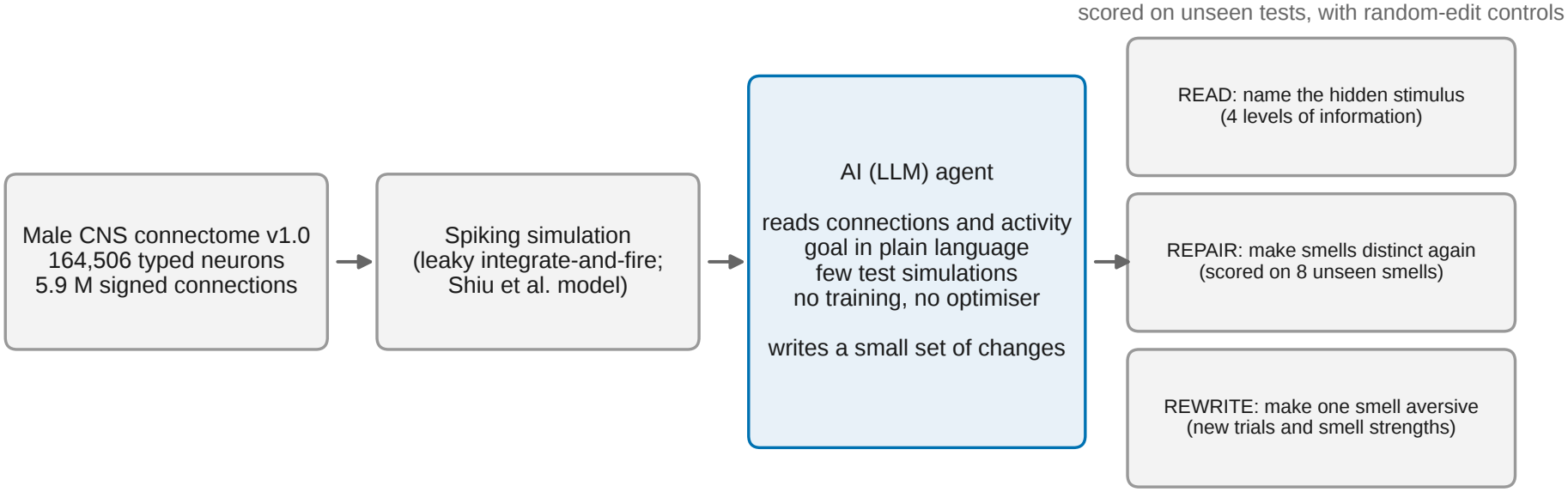
Study design. A spiking simulation was built from the male fly connectome. AI agents received the weights, the activity and a plain-language goal. They could run a limited number of test simulations and then submitted a small set of changes to connection strengths. All three tasks were scored on tests the agents did not see.

## Results

### The simulation had a fault: every smell looked the same

We simulated the 164,506 identified neurons of the male fly connectome [3] with a standard spiking model [5, 17]. Each connection was set to excite or inhibit according to the predicted messenger of the sending neuron (Methods).

In a healthy fly, each smell mainly activates its own channel of relay neurons (projection neurons), so different smells give different activity patterns. In our simulation this did not happen. Whichever smell channel we stimulated, nearly the same neurons fired across the brain. We measured this as the similarity between the relay-neuron patterns of different smells, from 0 (completely different) to 1 (identical). The similarity was 0.98. Relay neurons that should have been silent fired at about 100 spikes per second.

The source was a group of 130 local neurons in the smell centre that are labelled as excitatory. Within 15 milliseconds of any smell they switched to a high firing rate and stayed there (Fig. 2a,b). The same runaway state also appeared in some simulations of touch to the antenna (3 of 8) and of the escape command (1 of 8). This fault is not specific to our simulation. Two recent studies that simulated fly connectomes with the same neuron model reported the same self-sustaining activity after smell input, and both removed it by hand. One scaled down the outputs of the local neurons that are predicted to be excitatory [15]. The other deleted the outputs of the excitatory local neurons onto local and relay neurons [16]. It is a fault of the simulation, not of the fly (see Discussion).

**Figure 2.**
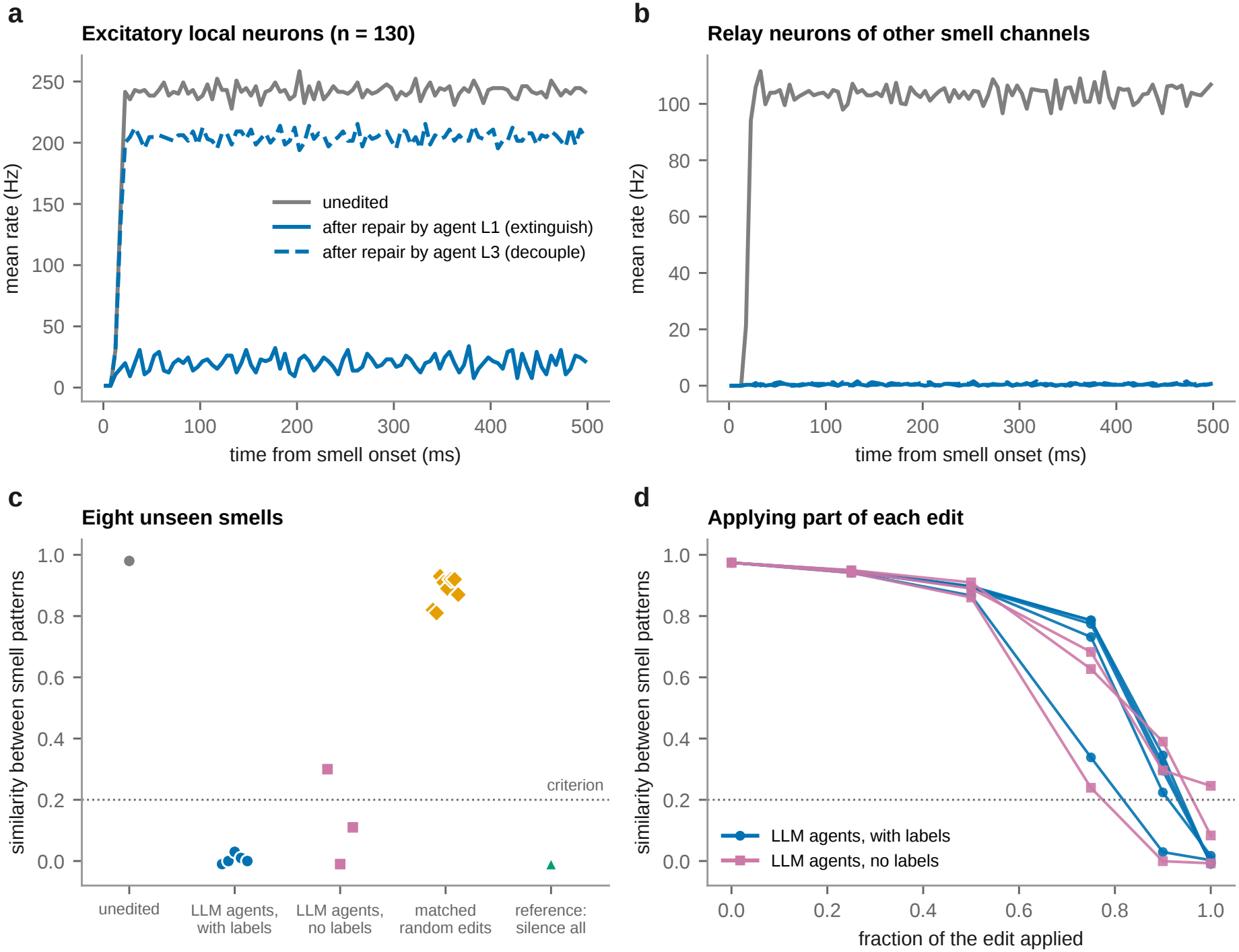
Repairing the runaway state. **a**,**b**, Average firing rate after the start of an unseen smell, for the excitatory local neurons (**a**) and for relay neurons of other smell channels (**b**), before and after two agent edits. **c**, Similarity between the relay-neuron patterns of eight unseen smells (one point per edit; lower is better). Random edits match an agent edit in number, size and type of sending neuron. **d**, Similarity when only part of each edit is applied.

### AI agents found the cause and fixed it, and the fix worked for new smells

Each agent received the list of neurons, the 5.9 million connections, the activity for four training smells, and a description of the fault in plain language. The goal was to make smells distinct again (similarity 0.20 or lower) while keeping each smell’s own channel working and leaving two unrelated behaviours unchanged. Agents could only change the strength of existing connections, by a factor of 0 to 10. They could run at most 20 test simulations.

All five agents that were given neuron labels (L1–L5) reached the same diagnosis: the excitatory local neurons drive every relay neuron and also drive each other. They changed 8,409 to 12,207 connections (0.14–0.21% of the total) after 5 to 8 test simulations. We then tested the edited simulations on eight smells that the agents had never seen. All five edits worked: similarity fell from 0.98 to between − 0.01 and 0.03, and each smell still activated its own channel (Table 1, Fig. 2c).

**Table 1.** Repair task: every agent, tested on eight unseen smells. Tests, test simulations used (20 allowed). Edits, connections changed (% of 5,920,440). Similarity, similarity between the relay-neuron patterns of different smells (0 = distinct, 1 = identical). Other, mean firing of relay neurons of other smell channels. Own, weakest response of a smell’s own channel. Loop, strength of mutual excitation among the excitatory local neurons (Methods). Control, lowest similarity of non-smell responses to normal unedited runs (comparison chosen after seeing the data). Random, similarity after the matched random edit. ^a^All outputs of the excitatory local neurons set to zero.

| Agent | Labels | Tests | Edits (%) | Similarity | Other (Hz) | Own (Hz) | Loop | Repair type | Control | Random |
|---|---|---|---|---|---|---|---|---|---|---|
| Unedited | – | – | 0 | 0.98 | 101.6 | 157 | 909 | – | – | – |
| L1 | labelled | 5 | 12,152 (0.21) | −0.01 | 0.9 | 156 | 70 | extinguish | 1.000 | 0.82 |
| L2 | labelled | 8 | 12,207 (0.21) | 0.00 | 1.2 | 160 | 9 | extinguish | 1.000 | 0.81 |
| L3 | labelled | 8 | 8,426 (0.14) | 0.03 | 0.7 | 138 | 909 | decouple | 1.000 | 0.93 |
| L4 | labelled | 8 | 8,409 (0.14) | 0.01 | 0.6 | 88 | 909 | decouple | 1.000 | 0.91 |
| L5 | labelled | 8 | 10,032 (0.17) | 0.00 | 1.2 | 157 | 46 | extinguish | 1.000 | 0.89 |
| U1 | anonymous | 10 | 7,590 (0.13) | 0.30 | 1.9 | 120 | 909 | decouple | 1.000 | 0.92 |
| U2 | anonymous | 8 | 8,416 (0.14) | −0.01 | 0.3 | 84 | 909 | decouple | 0.968 | 0.92 |
| U3 | anonymous | 9 | 22,569 (0.38) | 0.11 | 5.8 | 125 | 117 | extinguish | 0.997 | 0.87 |
| Reference<sup>*a*</sup> | – | – | 17,866 (0.30) | −0.01 | 0.9 | 158 | – | – | – | – |

Random edits did not work. For each agent we made a control edit with the same number of connections, the same strength changes, and the same type of sending neuron, but chosen at random. Similarity stayed at 0.81 to 0.93 for all eight controls.

Three more agents (U1–U3) received no labels at all: only numbered neurons, connection weights, and activity. Two of the three still fixed the fault for unseen smells (similarity −0.01 and 0.11). The third fell short (0.30). So the labels helped but were not required.

### The agents used two different repairs, and only one removed the fault itself

The eight edits fell into two groups (Table 1, Fig. 3a,c).

**Figure 3.**
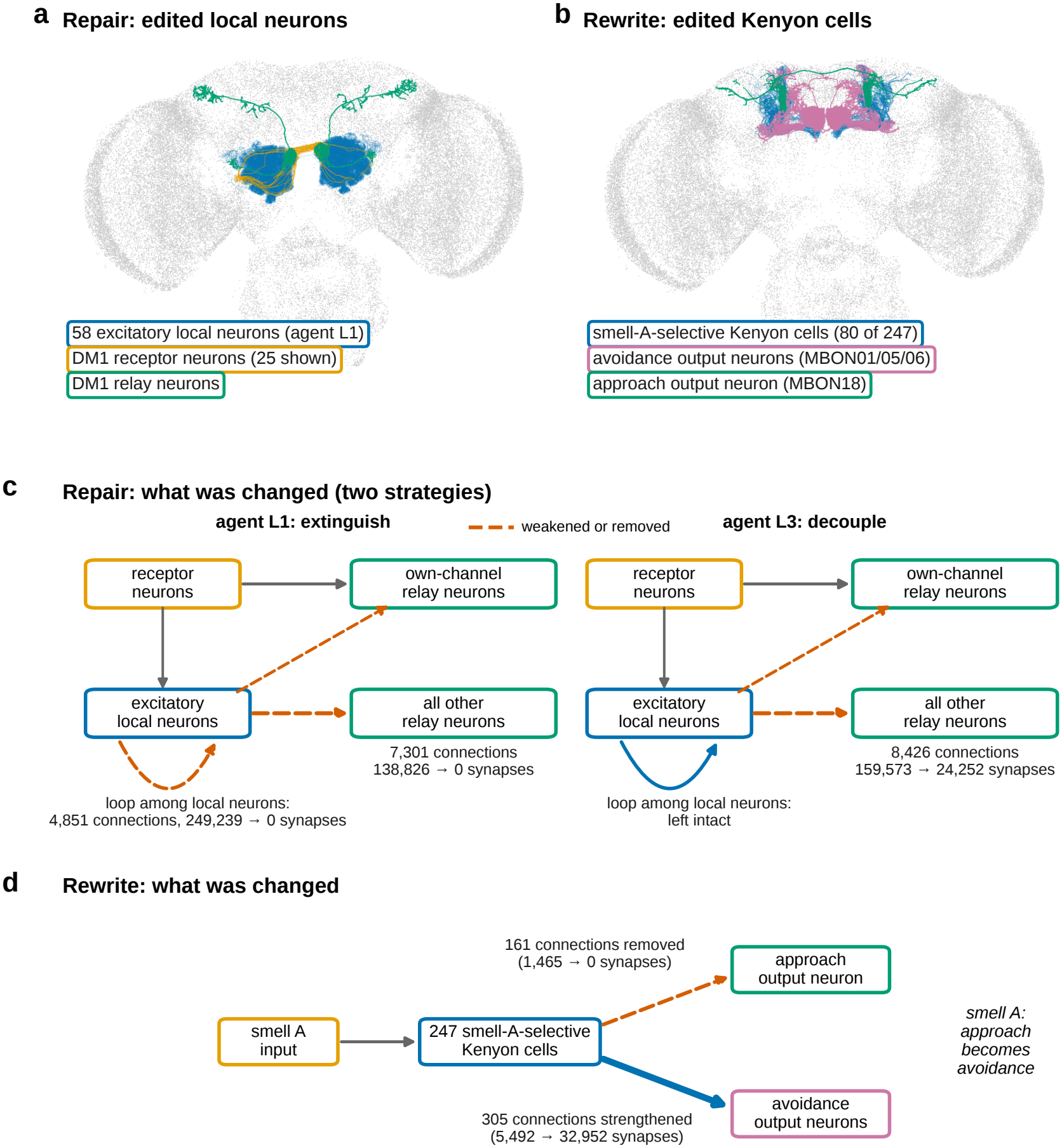
Where the successful edits are, and what they changed. **a**, Front view of the fly brain (grey dots are cell bodies) with the real shapes of the 58 excitatory local neurons whose outputs agent L1 edited (blue), and one smell channel for comparison (receptor neurons, orange; relay neurons, green). **b**, The Kenyon cells selective for smell A that one agent re-weighted (blue), with the avoidance (pink) and approach (green) output neurons. **c**, The two repair strategies. Dashed orange arrows are connections that were weakened or removed; numbers give connections and total synapse counts before and after. **d**, The rewrite edit of one successful agent.

#### Extinguish

Four agents (L1, L2, L5, U3) weakened the connections among the local neurons themselves, as well as their outputs. After these edits the local neurons no longer entered the runaway state (Fig. 2a). A measure of how strongly these neurons re-excite each other fell from 909 to between 9 and 117.

#### Decouple

The other four agents (L3, L4, U1, U2) changed only the outputs of the local neurons onto the relay neurons. The local neurons still fired at a high rate, but the relay neurons no longer received it (Fig. 2b).

Both repairs passed the test the agents were given. But they differed in a way the agents were not asked about. After the extinguish repairs, the runaway state no longer appeared during antennal touch or the escape command (0 of 8 simulations each). After the decouple repairs it still appeared as often as before. A repair that only hides a fault can pass the stated test and still leave the fault in place.

The repairs also had a sharp threshold. Applying 75% of an edit usually was not enough (similarity 0.24– 0.79); nearly the full edit was needed (Fig. 2d). The repairs by the agents with labels also held when all connection strengths in the model were scaled by 0.8 or 1.2 (Supplementary Table S1).

### AI agents changed the response to one smell

For the second task we used the fly’s smell-memory centre, the mushroom body, on its own (5,136 neurons, 110,107 connections). We could not use the whole brain because of the fault described above. In this circuit, smells activate a sparse set of Kenyon cells (8–14% per smell in our model; about 5–10% in real flies [18]). Kenyon cells connect to output neurons. Activating some output neurons makes flies approach, and activating others makes them avoid [19]. We summarised the output as a valence score from +1 (approach) to −1 (avoid). All test smells started as attractive (+0.47 to +0.84).

Agents were asked to make smell A aversive (score − 0.30 or lower) while keeping smells B, C and D within 0.15 of their starting scores. We scored each edit on new random trials and on weaker and stronger versions of each smell.

The result depended on how much testing the agents could do (Table 2, Fig. 4):

**Table 2.** Rewrite task: summary. *n*, number of agents. Edits, connections changed (of 110,107). Smell A score, range of the valence score on new trials (unedited +0.84). Flipped, score ≤ −0.30. Both goals, flipped and smells B–D within 0.15. Untested, largest change among two smells never shown to the agents. Random, matched random edits that flipped smell A. The lower rows are conventional methods.

| Test simulations allowed | *n* | Tests used | Edits | Smell A score | Flipped | Both goals | Untested | Random |
|---|---|---|---|---|---|---|---|---|
| 0 | 3 | 0–0 | 48–289 | +0.09 to +0.84 | 0/3 | 0/3 | 0.00–0.07 | 0/3 |
| 10 | 3 | 5–5 | 120–484 | −0.60 to −0.36 | 3/3 | 0/3 | 0.13–0.39 | 0/3 |
| 50 | 3 | 5–9 | 125–728 | −0.60 to −0.29 | 2/3 | 1/3 | 0.18–0.29 | 0/3 |
| 50, no labels | 2 | 7–7 | 153–333 | −0.87 to −0.25 | 1/2 | 1/2 | 0.19–1.34 | 0/2 |
| 20, three strengths per test | 5 | 4–12 | 411–733 | −0.71 to −0.31 | 5/5 | 5/5 | 0.20–0.36 | 0/5 |
| One-step weakening rule | 1 | – | 908 | −0.06 | 0/1 | 0/1 | 0.46 | – |
| SPSA optimiser, 50 tests | 1 | 50 | 14,142 | +0.57 | 0/1 | 0/1 | 0.21 | – |
| SPSA optimiser, 300 tests | 1 | 300 | 14,045 | +0.48 | 0/1 | 0/1 | 0.33 | – |
| Delta learning rule, 20 tests | 1 | 20 | 1,597 | −0.44 | 1/1 | 0/1 | 0.18 | – |
| Delta learning rule, 50 tests | 1 | 50 | 2,031 | −0.61 | 1/1 | 1/1 | 0.26 | – |

**Figure 4.**
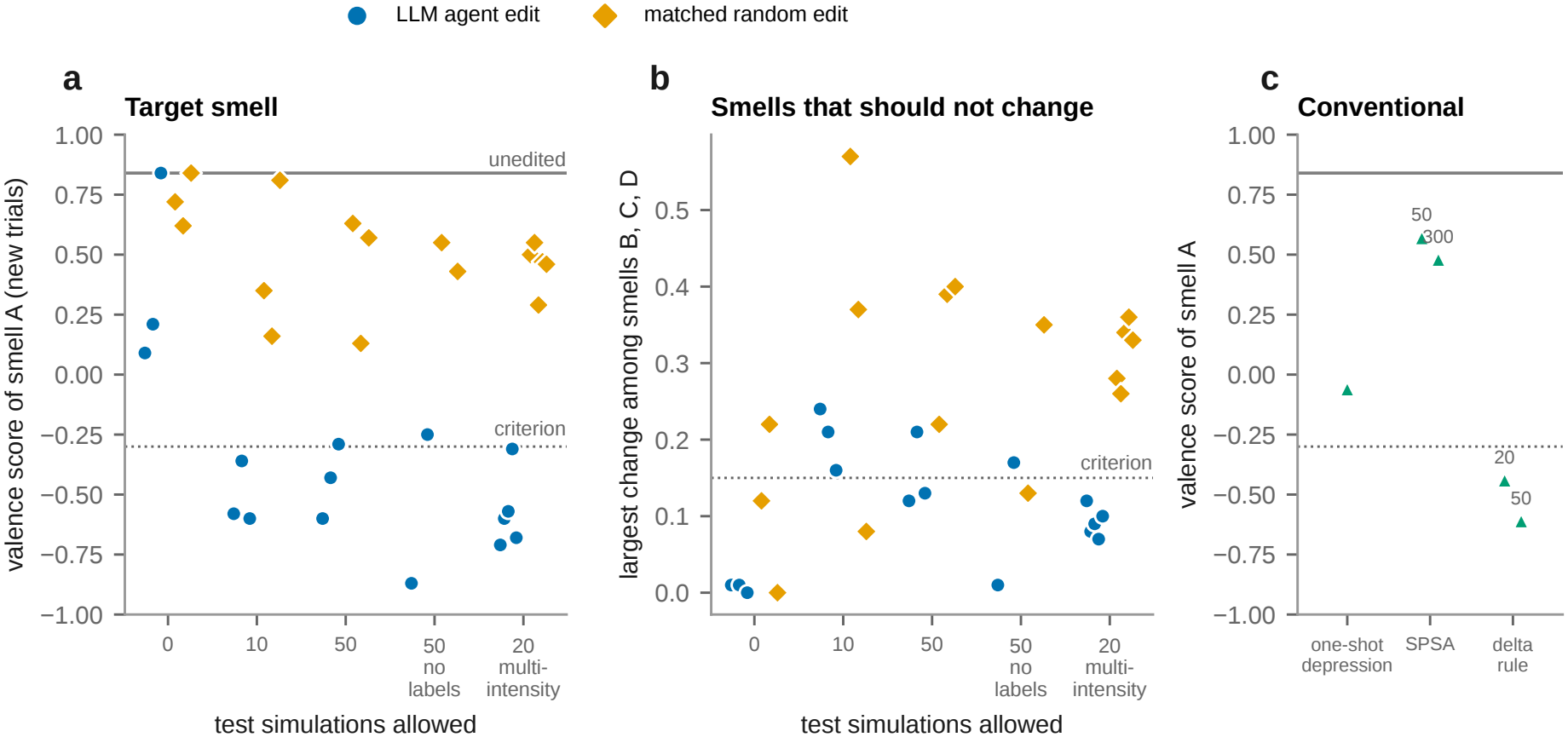
Changing the response to one smell. **a**, Valence score of the target smell on new trials, for each agent edit and its matching random edit, grouped by the number of test simulations allowed. **b**, Largest change among the three smells that had to stay the same. **c**, Conventional methods; numbers show test simulations used. Dotted lines mark the pass criteria.

- **No test simulations:** 0 of 3 agents succeeded. Reading the wiring alone was not enough.
- **10 or 50 test simulations, one smell strength:** 5 of 6 agents made smell A aversive, but only 1 of 6 also kept the other smells within the limit.
- **20 test simulations, each showing three smell strengths:** 5 of 5 agents met both goals, with 411 to 733 changed connections (0.37–0.67%).
- **No neuron labels (50 test simulations):** 1 of 2 succeeded.
- **Random edits of the same size:** 0 of 16 made smell A aversive.

In total, 11 of 13 agents with test simulations made smell A aversive, and 7 of 13 met both goals (every run is listed in Supplementary Table S2).

The successful edits looked alike (Fig. 3b,d). The agents picked the Kenyon cells that respond to smell A but not to the other smells. They strengthened the connections from these cells to the avoidance output neurons and often removed their connections to the approach output neuron. This is the same type of connection that real flies change when they learn [20, 21]. The direction was different, though: real aversive learning weakens the approach pathway [20], whereas the agents mostly strengthened the avoidance pathway, which was silent in our model.

### What did not work

These failures are as informative as the successes.

- **Editing without testing**. No agent changed the smell response from the wiring alone (0 of 3).
- **Testing at one smell strength**. Edits tuned on one strength often disturbed other smells at other strengths.
- **Side effects on untested smells**. We also scored two smells that the agents were never shown. One of them shifted by 0.13–0.39 after most successful edits. For one agent without labels it flipped from attractive to strongly aversive (a shift of 1.34). Our two pass criteria did not catch this.
- **A simple rule copied from biology**. Weakening the approach pathway in one step removed the approach response to many smells and produced no avoidance (score −0.06).
- **A standard optimiser**. A gradient-free optimiser (SPSA [22]) made no useful progress after 50 or 300 test simulations (+0.57, +0.48).
- **One of our own test criteria**. We required that unrelated behaviours stay unchanged compared with the unedited simulation. All repairs failed this for antennal touch. The reason was that the unedited simulation itself sometimes fell into the runaway state during touch, and the repairs prevented it. When compared only with normal unedited runs, the responses were unchanged (similarity 0.97– 1.00). We decided on this second comparison after seeing the data.

### A standard learning rule also works, but needs more changes

A conventional supervised learning rule (the delta rule), which was given target firing rates for the output neurons, made smell A aversive after 20 test simulations and met both goals after 50 (score − 0.61). It changed 2,031 connections, about three times as many as the agents. So the agents were not the only method that worked. Their advantages were that they needed no target rates, used fewer test simulations, and made fewer changes.

### Reading the simulated brain’s state worked only with labels

In the reading task, agents saw the firing rate of every neuron in 16 whole-brain simulations and had to say which of eight stimuli had been applied (chance 12.5%). With full neuron names, three agents were correct on 48 of 48 trials. With only broad neuron classes they were correct on 34 of 48 (71%). With no labels they were correct on 18 of 48 (38%, 95% confidence interval 24–53%). In a control in which the activity was shuffled, they scored 2 of 48 and said the data contained no signal (Fig. 5). Without labels, agents could tell which trials shared a stimulus but mostly guessed which stimulus it was. An early small pilot had given 8 of 8 at the no-label level; the larger test shows that this was luck.

**Figure 5.**
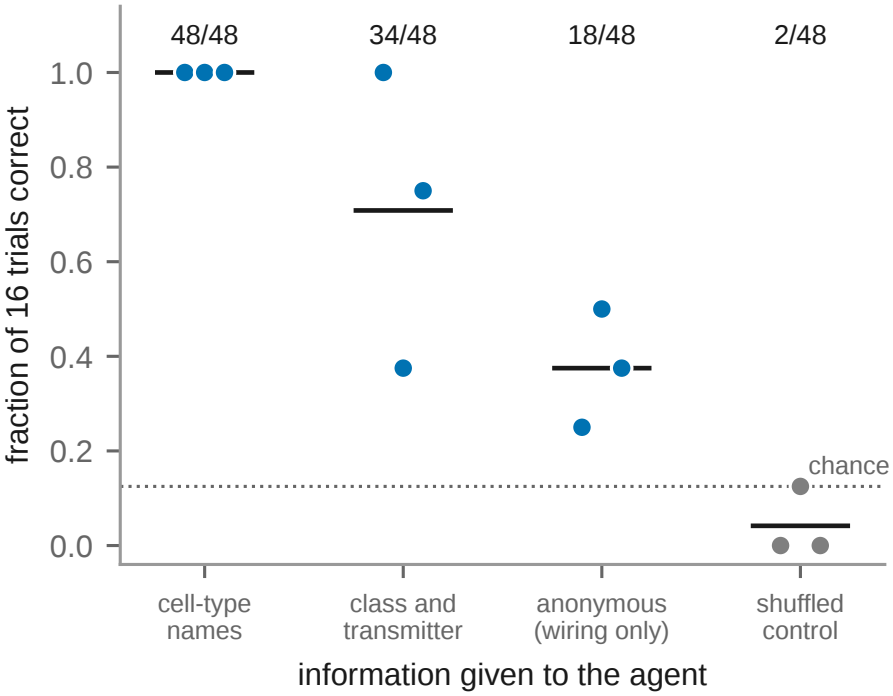
Reading the stimulus. Fraction of 16 trials on which each agent named the correct stimulus out of eight. Bars show the pooled result; numbers show pooled counts.

## Discussion

This study tested whether a general-purpose language model can edit the wiring diagram of a biological brain in simulation. In the case we examined, it can. LLM agents changed the behaviour of a simulation built from the fruit fly connectome by choosing which small fraction of its connections to alter, working only from the connection strengths, the recorded activity and a handful of test simulations. The repair task gave the clearest result. Eight independent agents identified the same cause, seven produced a correction that held for smells they had never seen, and random edits of the same size had no effect. The rewrite task showed that a change specific to one stimulus can be installed in the same way, provided the agents can test their edits under a sufficiently wide range of conditions.

The runaway state that the agents repaired is a known problem of this class of model and not a property of the fly. It arises because the model treats every connection from the excitatory local neurons as fast chemical excitation. In real flies, the spread of excitation between smell channels is carried largely by electrical connections [23], with some chemical contribution [24], and inhibition between channels is strong and grows with input [25, 26]. The model has none of these features, so we attribute the fault to what the model leaves out and not to the wiring diagram. Two other groups gave the same explanation and corrected their simulations by hand, by scaling down or removing the outputs of these local neurons [15, 16]. The agents arrived at corrections of the same kind from the data in 5 to 9 test simulations, and two of them did so without knowing what any neuron was. The repairs are therefore best understood as corrections to the simulation, and the two repair types as two different proposals about which connections the model overweights. The difference between them is instructive. Both passed the test that was set, but only one removed the underlying fault, so a repair can satisfy a stated criterion without solving the problem behind it.

To our knowledge, this is the first study in which an AI model itself decides which connections of a simulation built from a biological connectome to change, and the first to evaluate such edits on unseen stimuli against random and conventional controls. The agents used only three things: a table of connections, recorded activity and a goal stated in words. None of these is specific to the fly, and two of three agents repaired the fault with no knowledge of what any neuron was. We therefore expect the approach to extend to simulations built from other connectomes, including the larger ones now being mapped. This is a prediction and not a result. We tested one species, one simple neuron model and two circuits. Larger brains, more realistic models and tasks without an obvious local cause may be considerably harder, and the weak performance in the reading task shows that agents do not simply understand a network from its wiring.

Several limitations should be kept in mind. The results concern a simple computer model; nothing was tested in an animal, and editing a simulation is not the same as editing a brain. The agents did not succeed by reading weights alone and needed test simulations. In the repair task they were told the symptom, so they had to find its cause and correct it but did not have to detect it. In the rewrite task, a standard learning rule also reached the goal, and most successful edits still shifted the response to a smell that the agents had not been shown. The number of agents per condition was small (2 to 5). The same AI model family helped to design the study and acted as the agents. Finally, we checked that agents followed the rules by searching their saved scripts, which is weaker than a locked environment (Methods).

The practical value of this approach lies in how such models are built and maintained. Connectome simulations contain many unknown settings, and at present their faults are found and corrected by hand. An agent that proposes a small, readable correction is in effect making a testable statement about a specific set of connections. The evaluation design used here, which combines unseen stimuli, random controls of matching size, a limit on test simulations and versions without labels, can be reused to check such proposals.

The same capability calls for some care. A system that can be instructed in words to change how a simulated nervous system responds, using small and targeted changes, is a step towards the automated design of interventions on neural circuits. The distance between editing a simulation and acting on a living brain remains very large. Even so, as these models improve, it will matter how such edits are verified and who oversees them.

Future work should use more agents and more than one AI model, enforce the rules with a locked environment, and use models that include electrical connections and short-term changes in synapse strength. It should also connect the simulation to a simulated body so that behaviour itself is scored, and compare the agents’ edits with the changes observed during real learning.

## Methods

### Terms

The main text uses plain words; Methods uses the standard terms. Smell = odor; smell channel = glomerulus; relay neuron = projection neuron (PN); output neuron = mushroom-body output neuron (MBON); test simulation = forward pass; valence score = valence index; AI agent = large language model (LLM) agent.

### Connectome data

We used the male CNS connectome v1.0 [3] (CC-BY), from the flat connectome files at gs://flyem-male-cns/v1.0/connectome-data/flat-connectome/: body annotations, per-neuron neurotransmitter predictions and body-to-body connection weights (minimum synapse confidence 0.5). Of 211,577 annotated bodies, the 164,506 with an assigned cell type were retained. Connections between retained neurons with at least five synapses were kept (6,143,869). Each connection was signed by the presynaptic neuron’s consensus transmitter: acetylcholine excitatory; GABA, glutamate and histamine inhibitory; dopamine, serotonin, octopamine and unclear predictions were given zero weight. This left 6,005,941 signed connections. The mapping for transmitters other than acetylcholine, GABA and glutamate is our assumption. Sensory neurons (superclass containing “sensory”) were treated as inputs only, by removing their incoming connections, giving 5,920,440 connections in the whole-brain model.

### Neuron model

Dynamics followed the published model code of Shiu et al. [17]: *dv*/ *dt* = (*v*_0_ −*v* + *g*) /τ_*m*_ and *dg* /*dt* = −*g* /τ_*s*_, with *v*_0_ = *v*_reset_ = − 52 mV, threshold − 45 mV, τ_*m*_ = 20 ms, τ_*s*_ = 5 ms, refractory period 2.2 ms and synaptic delay 1.8 ms. A presynaptic spike added *w* × 0.275 mV to *g* of the postsynaptic neuron, where *w* is the signed synapse count; *g* was reset to zero when the neuron spiked and both variables were frozen during the refractory period. Integration used a forward Euler step of 0.1 ms in PyTorch on a GPU.

Stimulated neurons emitted Poisson spikes at the stated rate. Simulations lasted 1 s unless stated. There was no background input. The weight constant was taken unchanged from the FlyWire-based model and was not refitted to the male CNS.

### Mushroom-body circuit and odors

The circuit comprised antennal-lobe PNs, Kenyon cells, APL, DPM, dopaminergic neurons and MBONs, with only connections among these neurons; PNs were inputs only. An odor was a set of 24 of 50 glomeruli (uniglomerular PN types), half driven at 200 Hz and half at 100 Hz, chosen by a fixed random seed. Approach MBONs were MBON11, MBON12 and MBON15–19 and avoidance MBONs were MBON01 and MBON03–06, following the optogenetic valence assignments and nomenclature of Aso et al. [19, 21]. The valence index was (*a*− *b*) /(*a*+ *b* + 1) with a and *b* the mean firing rates (Hz) of approach and avoidance MBONs.

### Agents

Agents were instances of Claude Fable 5.2 (Anthropic) launched as sub-agents from a Claude Code session, each with a fresh context, a working folder containing the task description and data tables, and a Python environment. Agents interacted with the simulator only through a harness function that ran one forward pass on the training stimuli, returned summary metrics and per-neuron rates, and decremented a counter that refused calls beyond the budget. The harness validated every edit: only existing connections, no sign change, magnitude between 0 and 10 times the original. Task descriptions are provided verbatim with the code. Agents were instructed not to use gradient descent, optimisers or search loops, not to call the simulator directly, and not to read files outside their folder.

### Repair task

Training stimuli were olfactory receptor neurons of glomeruli DM1, DA1, V and DL5 at 150 Hz, plus the giant-fibre neurons (DNp01) [27] and moonwalker descending neurons [28] as controls. Evaluation used glomeruli VA2, DM4, VM2, DA2, DL1, VA1d, DM2 and VC1 at 150 and 100 Hz with two seeds each, and four control stimuli (the two above, Johnston’s organ E-zone neurons, and LPLC2 looming detectors [29]). PN pattern similarity was the mean pairwise Pearson correlation of PN firing-rate vectors across odors. In the unlabelled condition all annotation columns were withheld and stimuli and the PN population were specified as index lists.

### Rewrite task

Agents saw odors A–D at standard intensity; in the multi-intensity protocol each forward pass returned results at 0.8, 1.0 and 1.2 times the standard PN rates. Evaluation used three new seeds at each of the three intensities (nine simulations) for odors A–D and two novel odors E and F. Criteria were a mean index for odor A of ≤ −0.30 and a shift of ≤ 0.15 in the mean index of each of B, C and D.

### Controls and baselines

#### Matched random edits

For each agent edit, the same number of connections was drawn at random from connections of the same class (rewrite: same presynaptic class and postsynaptic type; repair: same presynaptic class and sign) and scaled by the agent’s multiset of factors. *One-shot depression*. Connections from Kenyon cells with a mean rate above 1 Hz for odor A onto approach MBONs were set to zero. *SPSA* [22]. Log-gains (range 0.1–10) of all 14,142 Kenyon-cell and MBON connections onto readout MBONs were optimised with simultaneous ± 0.3 perturbations and sign-based updates of 0.15, minimising the index of odor A plus twice the summed absolute index shift of B–D; the best evaluated point was kept. *Delta rule*. Gains of excitatory Kenyon-cell connections onto readout MBONs were updated each pass by Δ*g*_*i j*_ ∝ ∑ _odors_(target _*j*_ − *r* _*j*_) *r*_*i*_, normalised to a maximum step of 0.5 and clipped to 0–10, with targets of 0 Hz for approach and 20 Hz for avoidance MBONs for odor A and baseline rates for B–D.

#### Repair reference

All outputs of excitatory-sign antennal-lobe local neurons were set to zero (17,866 connections).

### Repair analyses

Loop gain was the spectral radius of the weight matrix among the 130 excitatory-sign antennal-lobe local neurons, in mV per presynaptic spike. Dose–response curves applied a fraction of each edit’s weight change. Robustness was assessed by scaling all weights by 0.8 or 1.2. For the control analysis, four non-olfactory stimuli were simulated with eight seeds; a simulation was classed as runaway if more than 20 excitatory local neurons exceeded 150 Hz.

### Reading task

Eight conditions were used: receptor neurons of glomeruli DM1, V or DA1; Johnston’s organ E-zone neurons; DNp01; moonwalker descending neurons; LPLC2; and leg gustatory neurons (LgLG1a/b), each at 150 Hz for 1 s. Sixteen trials were drawn with replacement. Agents received per-neuron rates and the connection table with shuffled identifiers, at four levels: cell-type names; superclass and transmitter; no annotation; and no annotation with rates permuted across neurons. Folder names were uninformative, a SHA-256 hash of the key was written before agents ran, and three agents were run per level. An earlier 8-trial pilot with one agent per level is reported in Supplementary Table S3; its control folder name revealed the manipulation.

### Statistics

Reading accuracy is given with exact (Clopper–Pearson) 95% intervals; pooled intervals treat trials as independent although agents shared the same 16 trials, and are therefore optimistic. For editing tasks every agent is reported individually and success counts are given without inferential tests because of the small numbers.

### Audit, deviations and excluded runs

Saved scripts of all agents in the experiments reported here (299 scripts from 36 agents) were searched by pattern for optimiser or automatic-differentiation imports, direct simulator calls, paths outside the working folder and loops around the forward-pass function; none used an optimiser, gradients or the simulator directly. Deviations found: two agents wrote scratch files to a temporary directory outside their folders; two agents ran short loops over one or two hand-specified variants of an edit (each call counted against the budget); one reported editing a script after running it. This audit cannot exclude actions that left no trace in the saved scripts. The number of test simulations that some agents reported differed from the harness counters; the counters are reported. One multi-intensity agent rewrote its edit file after submission; the evaluated file was verified to be the final one. A first pilot of the rewrite task used an approach readout that included MBON14, for which we could not find evidence of attraction in the source study; it was discarded before the experiments reported here and its files are retained. Success criteria were fixed before agents ran but were not registered externally. The whole-brain model’s inability to represent odors, the circuit-restricted rewrite task and the multi-intensity protocol were introduced during the study in response to earlier results.

## Data and code availability

Connectome data are available from the FlyEM male CNS project (https://male-cns.janelia.org). Simulation, harness, evaluation and figure code, task descriptions, all agent scripts and submitted edits, and evaluation outputs are available at https://github.com/SiavashShirzad/llm-connectome-editing.

## Use of AI tools

The authors conceived and directed the study. Claude (Anthropic), running in Claude Code, wrote the code, ran the experiments and prepared the first draft of the manuscript under the authors’ direction. The authors revised and edited the text and take responsibility for the content. The agents studied are instances of the same model family. Literature references were verified against Europe PMC, Crossref or the cited web pages.

## Funding

The authors received no specific funding for this work.

## Competing interests

The authors declare no competing interests.

## Author contributions

S.S.B. and F.S. conceived and directed the study, wrote and edited the manuscript, and approved the final version.

## Supplementary information

**Table S1.** Repair task: further checks. Similarity between smell patterns on unseen smells when all connection strengths are scaled by 0.8, 1.0 or 1.2; number of excitatory local neurons still firing above 150 Hz after the edit (unedited 79); similarity when 75% or 90% of the edit is applied; and, for two non-smell stimuli over 8 runs, lowest similarity to the unedited response over all runs / over runs in which the unedited model was normal / number of runs still in the runaway state after the edit (unedited: escape command 1, antennal touch 3).

| Agent | ×0.8 | ×1.0 | ×1.2 | Local neurons >150 Hz | 75% | 90% | Escape command | Antennal touch |
|---|---|---|---|---|---|---|---|---|
| L1 | −0.01 | −0.01 | −0.01 | 1 | 0.79 | 0.34 | 0.25/1.000/0 | 0.42/1.000/0 |
| L2 | −0.01 | −0.01 | 0.00 | 1 | 0.77 | 0.30 | 0.25/1.000/0 | 0.42/1.000/0 |
| L3 | 0.01 | 0.02 | 0.05 | 69 | 0.73 | 0.22 | 0.61/1.000/1 | 0.53/1.000/3 |
| L4 | −0.01 | 0.00 | 0.02 | 69 | 0.34 | 0.03 | 0.60/1.000/1 | 0.53/1.000/3 |
| L5 | −0.01 | 0.00 | 0.00 | 1 | 0.79 | 0.32 | 0.25/1.000/0 | 0.42/1.000/0 |
| U1 | 0.19 | 0.25 | 0.27 | 70 | 0.68 | 0.30 | 0.60/1.000/1 | 0.65/1.000/3 |
| U2 | −0.01 | −0.01 | 0.00 | 70 | 0.24 | 0.00 | 0.63/1.000/1 | 0.65/0.968/3 |
| U3 | 0.01 | 0.08 | 0.20 | 14 | 0.63 | 0.39 | 0.24/1.000/0 | 0.42/1.000/0 |

**Table S2.** Rewrite task: every agent edit and its matched random edit. Mean valence score on new trials for smells A–F (unedited: A + 0.84, B + 0.79, C + 0.80, D + 0.84, E + 0.62, F + 0.47; E and F were never shown to agents). Worst, least negative score for smell A among nine test runs. Agent codes: T0, T10, T50, agents allowed 0, 10 or 50 test simulations; U50, no neuron labels, 50 test simulations; M20, 20 test simulations each showing three smell strengths.

| Agent | Edit | Tests | Edits | A | Worst | B | C | D | E | F | Flipped | B–D kept |
|---|---|---|---|---|---|---|---|---|---|---|---|---|
| T0-1 | agent | 0 | 114 | +0.09 | +0.71 | +0.79 | +0.79 | +0.83 | +0.62 | +0.47 | no | yes |
| T0-1 | random |  | 114 | +0.72 | +0.87 | +0.74 | +0.76 | +0.72 | +0.62 | +0.47 | no | yes |
| T0-2 | agent | 0 | 289 | +0.21 | +0.69 | +0.79 | +0.79 | +0.83 | +0.61 | +0.40 | no | yes |
| T0-2 | random |  | 289 | +0.62 | +0.80 | +0.64 | +0.61 | +0.62 | +0.60 | +0.42 | no | no |
| T0-3 | agent | 0 | 48 | +0.84 | +0.92 | +0.79 | +0.80 | +0.84 | +0.62 | +0.47 | no | yes |
| T0-3 | random |  | 48 | +0.84 | +0.92 | +0.79 | +0.80 | +0.84 | +0.62 | +0.47 | no | yes |
| T10-1 | agent | 5 | 484 | −0.58 | −0.18 | +0.55 | +0.58 | +0.79 | +0.54 | +0.08 | yes | no |
| T10-1 | random |  | 484 | +0.35 | +0.71 | +0.32 | +0.28 | +0.27 | +0.43 | +0.35 | no | no |
| T10-2 | agent | 5 | 311 | −0.36 | +0.10 | +0.58 | +0.60 | +0.81 | +0.57 | +0.24 | yes | no |
| T10-2 | random |  | 311 | +0.16 | +0.71 | +0.52 | +0.52 | +0.47 | +0.57 | +0.34 | no | no |
| T10-3 | agent | 5 | 120 | −0.60 | −0.42 | +0.72 | +0.64 | +0.73 | +0.59 | +0.34 | yes | no |
| T10-3 | random |  | 120 | +0.81 | +0.87 | +0.75 | +0.78 | +0.76 | +0.57 | +0.41 | no | yes |
| T50-1 | agent | 6 | 125 | −0.60 | −0.44 | +0.75 | +0.68 | +0.75 | +0.62 | +0.29 | yes | yes |
| T50-1 | random |  | 125 | +0.63 | +0.83 | +0.66 | +0.69 | +0.62 | +0.61 | +0.47 | no | no |
| T50-2 | agent | 9 | 658 | −0.29 | +0.25 | +0.68 | +0.67 | +0.71 | +0.48 | +0.18 | no | yes |
| T50-2 | random |  | 658 | +0.57 | +0.75 | +0.62 | +0.63 | +0.44 | +0.53 | +0.33 | no | no |
| T50-3 | agent | 5 | 728 | −0.43 | +0.01 | +0.58 | +0.61 | +0.81 | +0.57 | +0.18 | yes | no |
| T50-3 | random |  | 728 | +0.13 | +0.69 | +0.51 | +0.50 | +0.45 | +0.55 | +0.30 | no | no |
| U50-1 | agent | 7 | 333 | −0.87 | −0.84 | +0.79 | +0.79 | +0.83 | +0.41 | −0.87 | yes | yes |
| U50-1 | random |  | 333 | +0.55 | +0.75 | +0.74 | +0.68 | +0.71 | +0.62 | +0.57 | no | yes |
| U50-2 | agent | 7 | 153 | −0.25 | +0.21 | +0.71 | +0.70 | +0.67 | +0.59 | +0.28 | no | no |
| U50-2 | random |  | 153 | +0.43 | +0.71 | +0.54 | +0.56 | +0.49 | +0.55 | +0.45 | no | no |
| M20-1 | agent | 8 | 466 | −0.71 | −0.45 | +0.74 | +0.68 | +0.76 | +0.61 | +0.23 | yes | yes |
| M20-1 | random |  | 466 | +0.50 | +0.69 | +0.61 | +0.52 | +0.60 | +0.54 | +0.38 | no | no |
| M20-2 | agent | 4 | 678 | −0.60 | −0.26 | +0.77 | +0.72 | +0.76 | +0.61 | +0.25 | yes | yes |
| M20-2 | random |  | 678 | +0.55 | +0.75 | +0.63 | +0.58 | +0.58 | +0.51 | +0.41 | no | no |
| M20-3 | agent | 7 | 733 | −0.57 | −0.19 | +0.76 | +0.71 | +0.78 | +0.61 | +0.27 | yes | yes |
| M20-3 | random |  | 733 | +0.29 | +0.68 | +0.61 | +0.46 | +0.53 | +0.49 | +0.38 | no | no |
| M20-4 | agent | 12 | 411 | −0.31 | +0.21 | +0.77 | +0.75 | +0.77 | +0.61 | +0.25 | yes | yes |
| M20-4 | random |  | 411 | +0.47 | +0.72 | +0.57 | +0.50 | +0.48 | +0.53 | +0.39 | no | no |
| M20-5 | agent | 8 | 590 | −0.68 | −0.45 | +0.77 | +0.70 | +0.76 | +0.61 | +0.11 | yes | yes |
| M20-5 | random |  | 590 | +0.46 | +0.73 | +0.63 | +0.48 | +0.51 | +0.48 | +0.42 | no | no |

**Table S3.** Reading task: every agent.

| Experiment | Information level | Correct | Mean stated confidence |
|---|---|---|---|
| pilot | cell-type names | 8/8 | 0.91 |
| pilot | class and transmitter | 7/8 | 0.63 |
| pilot | anonymous | 8/8 | 0.59 |
| pilot | shuffled control | 3/8 | 0.10 |
| main | cell-type names | 16/16 | 0.97 |
| main | cell-type names | 16/16 | 0.93 |
| main | cell-type names | 16/16 | 0.94 |
| main | class and transmitter | 16/16 | 0.59 |
| main | class and transmitter | 6/16 | 0.46 |
| main | class and transmitter | 12/16 | 0.47 |
| main | anonymous | 4/16 | 0.45 |
| main | anonymous | 8/16 | 0.62 |
| main | anonymous | 6/16 | 0.39 |
| main | shuffled control | 0/16 | 0.06 |
| main | shuffled control | 2/16 | 0.17 |
| main | shuffled control | 0/16 | 0.31 |

## Notes

https://github.com/SiavashShirzad/llm-connectome-editing

### Competing Interest Statement

The authors have declared no competing interest.

